# A chromosome-level reference genome and annotation for sundial lupine (*Lupinus perennis*)

**DOI:** 10.64898/2026.12.14.773836

**Authors:** Cameron P. So, Cooper Kimball-Rhines, Anna Hargreaves, Daniel Schoen

## Abstract

Sundial lupine (*Lupinus perennis*) is a perennial legume that is native to eastern North America, considered at risk in multiple jurisdictions, and is a food source for several at-risk butterflies. Genomic work with this species has been constrained by the absence of a contiguous, annotated reference genome. Here, we present a phased chromosome-level reference genome generated from PacBio HiFi and Omni-C sequencing. The primary annotated haplotype (haplotype 2) spans 805.55 Mb across 684 scaffolds, with contig N50 value of 3.19 and scaffold N50 value of 29.27 Mb. The alternate haplotype (haplotype 1) spans 785.72 Mb across 1,657 scaffolds, with corresponding contig and scaffold N50 values of 2.90 and 27.97 Mb. In each haplotype, 24 scaffolds longer than 10 Mb contain 84.79% and 86.32% of the respective assembly spans, consistent with the expected chromosome number of 2n = 48. Using the eukaryota_odb10 marker set, BUSCO recovered 98.43% and 98.04% complete marker groups in the primary and alternate haplotypes, respectively. Corresponding completeness estimates using fabales_odb12 were 90.9% and 90.7%. Genome annotation identified 36,220 protein coding genes using *ab initio* gene prediction, which was supported by RNA-seq from six tissue types and protein homology. Repetitive elements comprise 70.50% of the primary assembly. Combined chloroplast and mitochondrial matches cover 10.84 Mb and 34.78 Mb across primary and alternate haplotypes, found predominantly outside the largest 24 scaffolds. This reference genome supports studies of conservation genomics, adaptation, and genome evolution in the genus *Lupinus*.

## INTRODUCTION

*Lupinus perennis* (L.; Fabaceae; also called sundial lupine, wild lupine, and blue lupine) is a long-lived perennial wildflower of North America (**Fig. 1A**). Sundial lupine occurs in open sandy environments, including oak savannahs, tall-grass prairies, pine barrens, coastal dunes, and inland sand plains. It is native to the Great Lakes and Appalachian regions of Canada and the USA. Its range spans from its western limit south-west of Lake Superior, east past Lake Ontario (where it occurs in Canada at the northern edge of its range), then extends south down the Appalachian Mountains toward the Gulf of Mexico in Florida (**Fig. 1B**). It typically occupies sandy soils, which are relatively dry and nutrient-poor, and performs best in open conditions with high light availability and low canopy cover (Pavlovic and Grundel, 2009; Walsh, 2017; Blondeau, 2023; Petitta *et al*., 2023). The species develops a deep taproot with indeterminate growth and reproduces both clonally and through seed. Multiple rosettes may emerge from a single rhizome, making it difficult to identify genets unless distinct patches are formed. In the Great Lakes portion of the species’ range, plants generally emerge in early spring, flower from May through June, and disperse seed during June and July, after which above ground tissue dies back for fall and winter.

**Figure 1:**
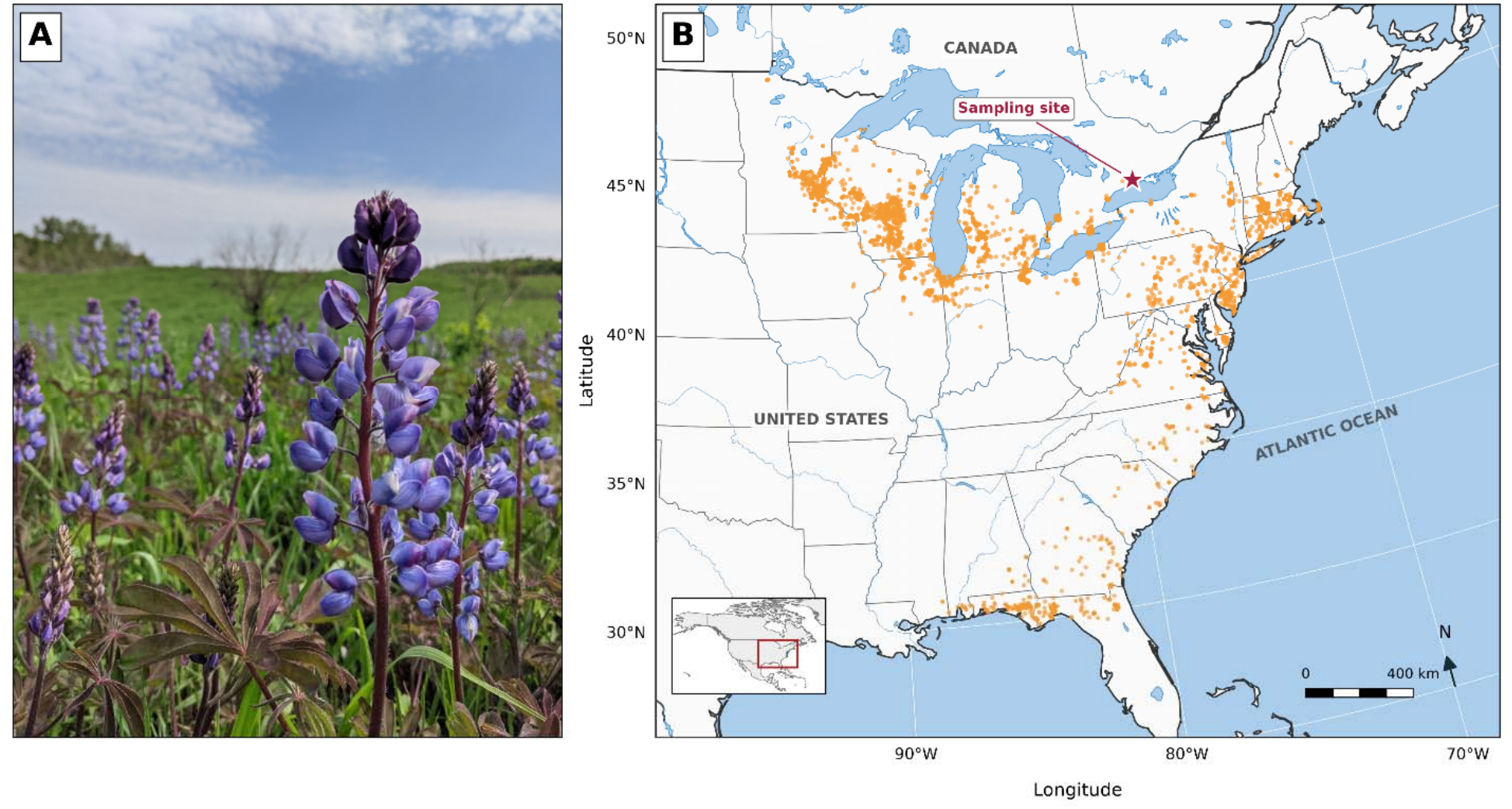
***Lupinus perennis* and its recorded geographic distribution**. (**A**) A field photograph of *L. perennis* in Ontario, Canada. (**B**) Occurrence records from the Global Biodiversity Information Facility (GBIF), including observations from iNaturalist and digitized herbarium records. Points were obtained in January 2026 and screened using the **R** package CoordinateCleaner (Zizka et al., 2019). Additional manual screening removed sensitive populations and added newly discovered populations. Note that observed populations include wild and restored populations. The red star indicates the sampling locality of the individual used to produce the reference assembly, which is found in Ontario, Canada. The inset map locates the mapped region within North America. **Alt Text:** Image of sundial lupine (*Lupinus perennis*) and a map of the species’ recorded geographic distribution across eastern North America, with the sampling site of the reference genome marked in southern Ontario in Canada.

Habitat loss has threatened *L. perennis* and specialist butterflies that depend on it. Historically, Indigenous burning, lightning-ignited fires, and grazing by large herbivores such as bison, helped maintain oak savannas and other suitable open habitats in portions of the species’ range (Nowacki and Abrams, 2008; Mueller *et al*., 2021). Following European settlement, much of the available habitat has been eliminated by land conversion via agriculture and urban development, fire suppression, and the loss of large grazers. Habitat loss and fragmentation have contributed to declines across much of *L. perennis’* range, which in turn contributed to declines in butterfly species that rely on sundial lupine as a food source. These include the endangered Karner blue (*Plebejus samuelis*), frosted elfin (*Callophrys irus*), mottled duskywing (*Erynnis martialis*), and eastern Persius duskywing butterflies (*E. persius persius*) (Haack, 1993; COSEWIC, 2016, 2019). Currently, sundial lupine is considered imperiled in Ontario in Canada and at risk in at least 13 US states, despite being ranked globally secure (NatureServe, 2026). Interestingly, *Lupinus perennis* is considered highly invasive in Norway (Solstad *et al*., 2023).

In response to declines of native *L. perennis* and its associated butterfly species, many conservation organizations actively manage lupine populations. While measures to improve habitat availability and quality remain crucial, conservation programs also supplement smaller populations with seed and establish new populations in suitable sites (Meyer, 2006). These conservation interventions raise practical questions about how to choose source populations that support population establishment while maintaining genetic diversity and the potential to adapt to on-going climate warming. Addressing these questions requires an understanding of population structure, local adaptation, and the consequences of inbreeding. A reference genome provides support for investigating these processes, and together with ecological and experimental studies, can inform seed sourcing and conservation management.

In addition to its conservation significance, sundial lupine is an emerging system for ecological and evolutionary research. Ecological studies have examined responses to fire and habitat conditions (Grigore and Tramer, 1996), relationships between plant phenology and host-plant quality for specialist herbivores (Grundel *et al*., 1998; Pavlovic and Grundel, 2009), and how population size, density and position within the species’ range influence pollination success. Evolutionary ecology studies have tested how inbreeding depression varies with population size (Shi *et al*., 2005; Michaels *et al*., 2008), while microsatellite-based studies have characterized genetic diversity, inbreeding, and population structure at regional and range-wide scales, revealing geographic patterns of genetic diversity and differentiation (Shi, 2004; Gibbs *et al*., 2012; Partridge *et al*., 2023; Petitta *et al*., 2025). Together, these studies have begun to reveal the ecological and evolutionary processes shaping *L. perennis* performance across its range. However, both theoretical and applied research has been limited by the lack of reference genome and comprehensive gene annotation. These resources would greatly further studying the genomic basis of adaptation, reconstructing demographic histories, quantifying inbreeding and deleterious genetic variation, and testing for hybridization with other *Lupinus* species.

Here, we present the first reference genome for *Lupinus perennis,* to empower eco-evolutionary and conservation genomics research. We used PacBio HiFi long reads and Omni-C proximity-ligation data to generate two haplotype-resolved, chromosome-level assemblies and annotated one haplotype using transcriptomic, protein-homology, and *ab initio* evidence. We assess assembly contiguity and completeness, and summarize repetitive sequence content and gene annotation results. To improve the utility of this reference genome, we map low coverage whole-genome sequences derived from multiple natural populations and provide a bioinformatic pipeline that identifies potential duplicative and paralogous sites that would otherwise affect downstream analyses and population genomic inferences (Linderoth, 2018; Dallaire *et al*., 2023). We also identify conserved gene-order relationships among *Lupinus* genomes, motivating future studies of genome evolution within the genus. Together, these resources provide a foundation for population genomic research in *L. perennis* and extend opportunities for comparative analyses across the genus *Lupinus*.

## METHODS

### Biological materials, library preparation, DNA sequencing, and genome assembly

We collected genetic material for the reference genome by sampling whole leaves from a single *L. perennis* plant growing in a remnant prairie population in Ontario, Canada on 13 June 2022 (44.1369, −78.1416). This small population occurs toward the northern range edge of the species’ geographic distribution (**Fig. 1B**). We acquired authorization from the landowner prior to sampling. Sampled leaves were immediately submerged in dry-ice and stored at −80°C until processing.

DNA extraction, sequencing, and genome assembly were performed by Dovetail Genomics (Scotts Valley, California, USA). High molecular weight DNA was extracted from frozen leaf tissue using a CTAB-phenol/chloroform protocol and sequenced using Pacific Biosciences (PacBio) HiFi long-read technology to a target depth of 30X. Omni-C proximity-ligation libraries, which capture contacts between DNA regions located near one another within cell nuclei, were sequenced on an Illumina HiSeqX platform to 15X depth of coverage per haplotype. PacBio HiFi and Omni-C reads were combined using hifiasm in Hi-C mode to generate two haplotype-resolved draft assemblies (Cheng *et al*., 2022). Each assembly was subsequently scaffolded using the Omni-C data and the Dovetail HiRise pipeline (Putnam *et al*., 2016). Omni-C libraries were aligned to the draft assembly using **BWA-MEM2** v2.2.1 (Li and Durbin, 2010; Li, 2013). Additional details are provided in the **Supplementary Methods**.

### Genome quality assessment

Assembly contiguity and sequence composition were assessed separately for both haplotype assemblies. We first searched the eukaryota_odb10 database for expected marker genes using BUSCO v4.0.5 in genome mode (255 ortholog groups; released 10 September 2020). We then updated our assessment using BUSCO v6.1.0 with the dataset fabales_odb12 (7,843 orthologous groups; released 22 May 2026), which contains orthologous groups within the Order Fabales. Given the 24 largest scaffolds likely represent the 24 nuclear chromosomes, we quantified the proportion of each assembly that was contained in these 24 scaffolds. We also visualized contact patterns along each haplotype assembly with Omni-C contact maps. While we attempted to minimize contamination during sampling and sequencing, we screened both assemblies for foreign-organism contamination using NCBI Foreign Contamination Screening (FCS) tool (FCS-GX v0.5.5) with database build 24 January 2023 and the *Lupinus perennis* ID 53236. Finally, we assessed sequence similarity to chloroplast and mitochondrial genomes using BLAST searches against *Lupinus albus* organellar references. Detailed procedures are provided in the **Supplementary Methods**.

### Plant material, RNA sequencing and genome annotation

We sampled six tissue types for RNA sequencing and genome annotation. At the McGill Phytotron (Montréal, Québec, Canada), we germinated seed originating from the same sampling population and grew plants to maturity within controlled growth chambers. Seeds were scarified to advance germination, sown in plastic tree pots (4×4” × 12” depth) containing a 50-50 Promix HP Mycorrhizae-sand mix, and inoculated with a commercial lupine inoculant. Growth chambers were set to 20 °C with 40 to 60% humidity and 16 h daylength. After 4 months of growth, we vernalized the plants at 4 °C for 2 months to initiate flowering. Following vernalization, we sampled 6 tissues: flower, leaf, root, stem, fruit (i.e. the seed pod) and seed. All tissues were frozen using liquid nitrogen and stored at –80 °C before being shipped for RNA processing.

RNA extraction, sequencing, and gene annotation were performed by Dovetail Genomics (Scotts Valley, California, USA). Total RNA was extracted using the QIAGEN RNeasy Plus kit following manufacturer protocols, then assessed for quantity and quality using Qubit RNA Assay and TapeStation 4200. Following DNase treatment and bead cleanup, libraries were prepared with ribosomal RNA depletion using the NEBNext Ultra II RNA Library Prep Kit and sequenced on an Illumina NovaSeq 6000 platform to generate 150 bp paired-end reads. We then annotated only the haplotype 2 assembly by integrating gene prediction models **AUGUSTUS** and **SNAP** with the RNA-seq and protein evidence (Stanke and Waack, 2003; Korf, 2004). Repetitive sequences were identified and soft-masked prior to protein-coding gene prediction using **RepeatMasker** (v4.1.0) (Smit *et al*., 2013). Gene models were evaluated for agreement with transcript and protein evidence, and putative functions were assigned by sequence similarity using **BLAST** (Altschul *et al*., 1990). Transfer RNA genes were annotated separately. We assessed the transcript completeness using **BUSCO** in transcriptome mode (v4.1.2 for eukaryota_odb10 and embryophyta_odb10; v6.1.0 for fabales_odb12). Finally, we performed functional annotation using **Mercator4** (v. 8.0) (Schwacke *et al*., 2019) and **eggNOG**-**mapper** (v. 3.0.0) (Cantalapiedra *et al*., 2021) using orthology assignments from the eggNOG 7 database (Hernández-Plaza *et al*., 2026). Homology searches used **DIAMOND** in sensitive mode (e-value ≤ 0.001), transferring GO, KEGG, COG and PFAM terms from orthologs within the automatically adjusted taxonomic scope (--tax_scope auto). Details on annotation software and filtering criteria are provided in the **Supplementary Methods**.

### Screening for putative paralogous read mapping

We screened low-coverage whole-genome sequences aligned against the haplotype 2 assembly for putative evidence of duplication and paralogy using **ngsParalog** (Linderoth, 2018). We first generated whole genome sequences from 18 populations sampled across the core and northern edge of *Lupinus perennis*’ range, from New Hampshire west through Ontario to Minnesota (**Table S1**). These sequences also form part of other studies on local adaptation, genetic load, inbreeding, and demographic histories (C. So PhD thesis, in prep). We then identified single nucleotide polymorphisms (SNPs) for each population using the software **ANGSD** to produce input data for **ngsParalog** (Korneliussen *et al*., 2014). We discovered deviant SNPs suspected of duplication and paralogy using both the calcLR and dupHMM functions in **ngsParalog** (Linderoth, 2018). Finally, we compared datasets for each population that filtered putative paralogous sites or included suspected paralogy. Details on parameter settings are available in the **Supplementary Methods,** and the full bioinformatic pipeline is available on GitHub [https://github.com/socameron/lupinus-perennis-reference-genome].

### Comparative genomics

Recent publications of *Lupinus* genomes and their annotations have made it possible to assess evolutionary gene conservation between *Lupinus* species. To demonstrate the potential utility of our reference for comparative gene studies, we identified and visualized syntenic relationships between *L. perennis* and five other *Lupinus* species. Using predicted protein sequences and their associated gene annotations, we identified orthogroups with **OrthoFinder** (v2.5; Emms and Kelly, 2019) and then identified conserved gene-order blocks with the R package **GENESPACE** (Lovell *et al*., 2022). The analysis included annotations from *L. albus* (Hufnagel *et al*., 2020), *L. angustifolius* (Hane *et al*., 2017), *L. mutabilis* (Pancaldi *et al*., 2024), *L. cosentinii* (Susek *et al*., 2025), and *L. digitatus* (Susek *et al*., 2025), and all 36,220 annotated protein-coding genes in the primary haplotype of *L. perennis*, distributed across 250 of its 684 scaffolds.

## RESULTS

### Genome assembly metrics

The two haplotype assemblies differ in contiguity; we selected haplotype 2 as the primary reference for annotation because it contains fewer scaffolds and has a higher scaffold N50. The primary and alternate haplotypes have contig N50 values of 3.19 and 2.90 Mb, respectively. HiRise scaffolding increased assembly contiguity to scaffold N50 values of 29.27 Mb and 27.97 Mb for the primary and alternate haplotypes (**Table S2; Fig. S1**). After scaffolding, the primary assembly spans 805.55 Mb across 684 scaffolds, whereas the alternate assembly spans 785.72 Mb across 1,657 scaffolds (**Table 1A**). Most assembled sequences are concentrated in the 24 largest scaffolds, which contain 84.79% of the primary haplotype and 86.32% in the alternate. GC content among resolved bases is 36.68% and 36.38%, respectively (**Fig. 2A–B**). Omni-C contact maps show prominent contact between nearby positions within scaffolds for both assemblies, providing qualitative support for their large-scale organization (**Fig. 2C–D**).

**Figure 2:**
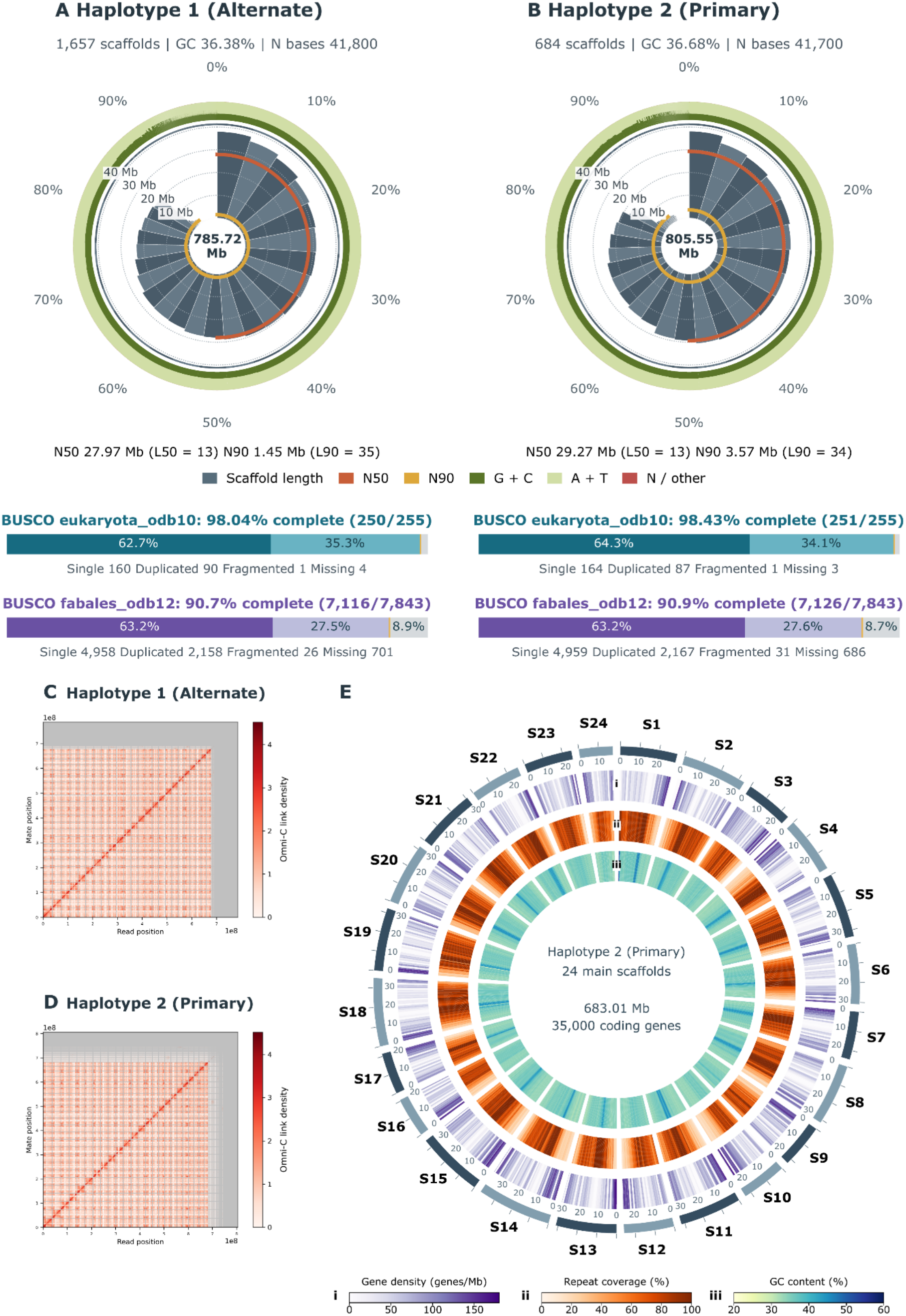
Assembly statistics, Omni-C contacts in the two haplotypes, and annotation statistics for haplotype 2. Haplotype 1 (alternate) is shown on the left and haplotype 2 (primary) on the right. (**A-B**) Scaffolds are ordered clockwise by decreasing length, showing the first 24 scaffolds comprise a large majority of the *Lupinus perennis* genome. The percentages outside the circular graph indicate the fraction of the assembly span. The outer rings show GC and AT nucleotides content. The grey bars indicate scaffold length in megabases. The orange and gold arcs mark N50 and N90 respectively. The horizontal bars show genome-mode BUSCO results for **eukaryota_odb10** (255 groups, v4.0.5) and **fabales_odb12** (7,843 groups, v6.1.0). **(C)** Haplotype 1 and **(D)** haplotype 2 Omni-C contact maps show the positions of paired reads along each assembly in base pairs. Darker red indicates more frequent contacts. The diagonal reflects frequent contacts between nearby genomic regions. **(E)** Gene density, repeat coverage, and GC content across the annotated haplotype 2 assembly. The main 24 scaffolds are arranged in scaffold-number order, with positions indicated in megabases. Together, the 24 scaffolds span 683.01 Mb, representing 84.79% of the assembly, and contain 35,000 of its 36,220 annotated protein-coding genes. From outside the circular plot and inwards, coloured tracks indicate (**E.i**) gene density in genes per megabase (purple), (**E.ii**) repeat coverage as a percentage of sequence, and (**E.iii**) GC content, with each metric calculated in non-overlapping 500 kb windows. Repeats cover 65.97% of the 24 scaffolds and 70.50% of the entire haplotype 2 assembly. **Alt Text:** Comparison of the two *Lupinus perennis* haplotype assemblies, showing scaffold lengths, genome completeness, and Omni-C contact maps, alongside gene density, repeat coverage, and Guanine-Cytosine content for the annotated primary haplotype.

**Table 1:** (A) Assembly metrics for alternate (haplotype 1) and primary (haplotype 2) assemblies. Genome-mode **BUSCO** results are shown separately for eukaryota_odb10 (255 groups; **BUSCO** v4.0.5) and fabales_odb12 (7,843 groups; **BUSCO** v6.1.0). Complete groups include single-copy and duplicated groups. **(B) Annotation and repeat statistics for the primary assembly.** Coding sequence (CDS) features represent individual coding segments rather than distinct genes. Lower annotation edit distance (AED) indicates stronger agreement between gene predictions and supporting evidence. Repeats describe the proportion of the assembly masked. **BUSCO** v4.1.2 assessed transcript completeness against **embryophyta_odb10** (1,614 ortholog groups) and **eukaryota_odb10** (255 ortholog groups). **BUSCO** v6.1.0 assessed the same transcripts in transcriptome mode against fabales_odb12 (7,843 ortholog groups).

| **A. Genome assembly metrics** |  |  |
| **Metric** | **Haplotype 1 (Alternate)** | **Haplotype 2 (Primary)** |
|---|---|---|
| Assembly span (bp) | 785,717,555 | 805,552,346 |
| Number of scaffolds | 1,657 | 684 |
| Largest scaffold (bp) | 37,948,894 | 38,117,124 |
| Scaffold N50 (bp) | 27,969,419 | 29,266,999 |
| Scaffold L50 | 13 | 13 |
| Scaffold N90 (bp) | 1,454,890 | 3,574,288 |
| Scaffold L90 | 35 | 34 |
| HiRise joins | 405 | 402 |
| HiRise breaks | 2 | 4 |
| Gaps | 405 | 402 |
| Ns per 100 kb | 5.32 | 5.18 |
| Complete BUSCOs (eukaryota_odb10) | 250/255 (98.04%) | 251/255 (98.43%) |
| Complete single-copy BUSCOs (eukaryota_odb10) | 160/255 (62.75%) | 164/255 (64.31%) |
| Complete duplicated BUSCOs (eukaryota_odb10) | 90/255 (35.29%) | 87/255 (34.12%) |
| Fragmented BUSCOs (eukaryota_odb10) | 1/255 (0.39%) | 1/255 (0.39%) |
| Missing BUSCOs (eukaryota_odb10) | 4/255 (1.57%) | 3/255 (1.18%) |
| Complete BUSCOs (fabales_odb12) | 7116/7843 (90.7%) | 7126/7843 (90.9%) |
| Complete single-copy BUSCOs (fabales_odb12) | 4958/7843 (63.2%) | 4959/7843 (63.2%) |
| Complete duplicated BUSCOs (fabales_odb12) | 2158/7843 (27.5%) | 2167/7843 (27.6%) |
| Fragmented BUSCOs (fabales_odb12) | 26/7843 (0.3%) | 31/7843 (0.4%) |
| Missing BUSCOs (fabales_odb12) | 701/7843 (8.9%) | 686/7843 (8.7%) |
| Complete BUSCOs with internal stops (fabales_odb12) | 242/7116 (3.4%) | 242/7126 (3.4%) |
| NCBI FCS-GX flagged sequences | 0 | 0 |
| NCBI FCS-GX flagged bases (bp) | 0 | 0 |
| **B. Annotation and repeat statistics** |  |  |
| **Section** | **Metric** | **Value** |
| Annotation | Total genes | 36827 |
| Annotation | Protein-coding genes / mRNAs | 36220 |
| Annotation | tRNA genes | 607 |
| Annotation | Exons | 199199 |
| Annotation | CDS features | 197205 |
| Annotation | Single-exon genes | 5102 |
| Annotation | Transcript sequence total (bp) | 54815207 |
| Annotation | CDS feature span (bp) | 54329289 |
| Annotation | Mean transcript length (bp) | 1488.45 |
| Evidence | Mean AED | 0.2496 |
| Evidence | Gene models with AED ≤ 0.5 | 31,545 (85.7%) |
| Repeats | Genome masked (%) | 70.5 |
| Repeats | Class I TEs (%) | 28.08 |
| Repeats | Class II TEs (%) | 9.17 |
| Repeats | Simple repeats (%) | 9.98 |
| Repeats | Low-complexity (%) | 0.3 |
| BUSCO | Complete embryophyta_odb10 | 1,319/1,614 (81.7%) |
| BUSCO | Complete eukaryota_odb10 | 223/255 (87.5%) |
| BUSCO | Complete fabales_odb12 | 5,613/7,843 (71.6%) |

### Assembly completeness

Assembly completeness is similar between the two haplotypes within each **BUSCO** dataset tested (**Table 1A**; **Fig. 2A–B**). Using eukaryota_odb10, **BUSCO** identified 251 of 255 orthologues (98.43%) in the primary haplotype, including 164 single-copy and 87 duplicate orthologues. The alternate haplotype contains 250 complete orthologues (98.04%), including 160 single-copies and 90 duplicates. Using fabales_odb12, we identified 7,126 of 7,843 orthologues (90.9%) as complete in the primary haplotype, comprising 4,959 single-copies and 2,167 duplicates. The alternate haplotype contains 7,116 complete orthologues (90.7%), including 4,958 single-copies and 2,158 duplicates. In each haplotype, 242 complete orthologues contain internal stop codons.

### Contamination screening

The FCS-GX tool flagged no sequences or bases as foreign-organism contamination in either assembly (**Table 1A**). Database alignment coverage is 36.7% for the primary haplotype and 40.6% for the alternate. No sequences were removed following this screening.

### Chloroplast and mitochondrial composition

The chloroplast or mitochondrial sequences that matched the *L. albus* reference were predominantly from scaffolds outside the 24 largest scaffolds in both haplotypes (**Fig. S2**). Combined matches cover 10.84 Mb (1.35%) of the primary assembly and 34.78 Mb (4.43%) of the alternate assembly. The matched fraction is 0.10% for the primary and 0.09% for the alternate haplotype across the 24 largest scaffolds, compared with 8.28% and 31.81% across the remaining scaffolds. Chloroplast matches account for 9.83 and 33.62 Mb, and mitochondrial-reference matches for 1.17 and 1.72 Mb, in primary and alternate haplotypes respectively. We note that this analysis describes sequence similarity only and that matching scaffolds do not represent complete organellar genomes.

### Gene annotation and completeness

Prior to gene annotation, we masked repetitive sequences in the primary haplotype. We found that repetitive sequences account for 567.89 Mb (70.50%) of the primary assembly (**Table 1B**). Class I retrotransposons account for 28.08% of the assembly and Class II DNA transposons for 9.17%. Simple repeats and low-complexity sequences accounted for 9.98% and 0.30%, respectively. Repeat coverage is 65.97% across the 24 largest scaffolds, with local variation shown in non-overlapping 500-kb windows (**Fig. 2E**).

In the primary haplotype, our annotation identified 36,827 genes, comprising 36,220 protein-coding genes and 607 tRNA genes (**Table 2**). The annotation contains 199,199 exon features and 197,205 CDS segments, with 5,102 single-exon genes. Annotated transcript sequences total 54.82 Mb, with a mean length of 1,488 bp and a summed CDS-segment length of 54.33 Mb. The mean annotation edit distance (AED) is 0.250 across all 36,827 gene models. 31,545 models (85.7%) have AED values of 0.5 or lower, suggesting most predicted genes are well supported by the available transcript and protein alignments. About 96.6% of the total genes discovered are found on the 24 largest scaffolds (∼35,000 protein coding genes; **Fig. 2**), with the remaining 1,220 found on the smaller scaffolds. Protein-coding genes occur on 250 of the 684 scaffolds. **Figure 2E** summarizes gene density, repeat coverage, and GC content along the 24 largest scaffolds. Gene ontology assignment using **eggNOG** indicates the presence of many protein categories expected in plant cells. **Mercator** successfully annotated 24,737 (68.30%) of submitted sequences, which were assigned to 7,353 gene function categories.

The predicted transcript set contains 1,319 of 1,614 complete embryophyta_odb10 **BUSCO** groups (81.7%), including 1,307 single-copy and 12 duplicated groups (**Table 2**). A further 22 groups (1.4%) are fragmented and 273 (16.9%) are missing. With eukaryota_odb10, 223 of 255 groups (87.5%) are complete, four (1.6%) are fragmented, and 28 (11.0%) are missing. With fabales_odb12, 5,613 of 7,843 groups (71.6%) are complete, 89 (1.1%) are fragmented, and 2,141 (27.3%) are missing. For comparison, **BUSCO** identifies 251 complete eukaryota_odb10 groups and 7,126 complete fabales_odb12 groups in the primary assembly (**Table 1B**).

### Gene synteny with other Lupinus species

We identified conserved gene order between *L. perennis* and all five *Lupinus* species with annotated genomes: *L. albus*, *L. angustifolius*, *L. cosentinii*, *L. digitatus*, and *L. mutabilis* (**Fig. 3**). The analysis included 214,823 protein-coding gene models across the six species, including all 36,220 models from primary haplotype of *L. perennis*. Each of the 24 largest *L. perennis* scaffolds contain syntenic blocks with each comparison species.

**Figure 3:**
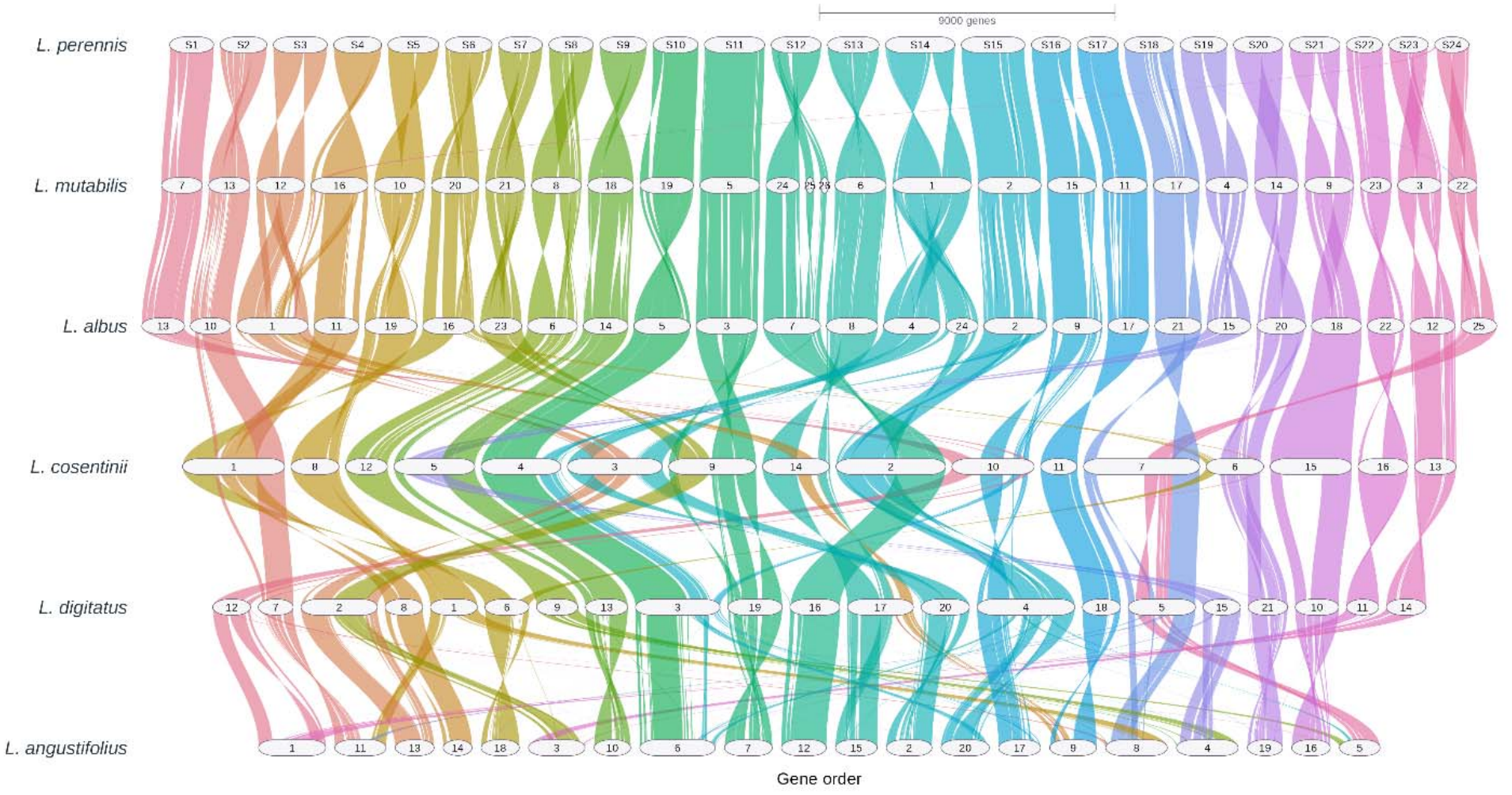
Conserved syntenic blocks among *Lupinus perennis*, *L. albus*, and *L. angustifolius*, *L. cosentinii, L. digitatus*, and *L. mutabilis*. The riparian plot shows genomic regions with conserved gene order inferred using **GENESPACE** (Lovell *et al*., 2022). Each row indicates a species. Chromosomes and scaffolds are scaled by gene rank. Ribbons connect syntenic blocks between adjacent rows and are coloured by their association with a *L. perennis* scaffold. The rows are arranged to reduce ribbon crossings. Inference included all 36,220 protein-coding genes on the 250 annotated scaffolds of *L. perennis* haplotype 2. Only the 24 largest scaffolds (S1–S24) are shown. **Alt Text:** Comparison of conserved gene order across six *Lupinus* species. The coloured ribbons connect corresponding genomic regions between species, linking the largest 24 scaffolds from *L. perennis* to other *Lupinus* genomes.

### Putative paralogy along the genome

We identified putative paralogous sites and regions across multiple populations, which could distort downstream inferences from genomic analyses. Across 18 populations, we identified 40,153,705 putative paralogous SNPs in at least one population using the function ‘calcLR’ in **ngsParalog**, representing 55.5% of the 72,311,918 tested SNPs across the primary haplotype (**Table S3**). Population-specific paralogous fractions of sites tested ranged from 29.2% to 70.6% after Benjamini–Hochberg correction (adjusted *P* < 0.05). Using the function ‘dupHMM’, we extended our search to genomic intervals. In 17 of 18 populations, we found regions spanning 45.78–68.08 Mb (5.7–8.4% of the entire haplotype assembly), whereas in population MN.3 regions spanned 247.97 Mb (30.8%; **Table S4**). After excluding putative paralogous sites and regions, we retained 91.2-94.0% of the initially callable sites across the 24 main scaffolds in 17 populations, compared with 69.0% in population MN.3 (**Table S4D**).

## DISCUSSION

The two haplotype assemblies of *Lupinus perennis* (sundial lupine) are highly contiguous and offer a resource for future research. The 24 largest scaffolds of the primary haplotype (haplotype 2) span 84.79% of the assembly and contain 35,000 of its 36,220 annotated protein-coding genes (**Fig. 2E**). These scaffolds preserve the genomic neighbourhoods of most annotated genes and likely represent the 24 nuclear chromosomes. Genome completeness is also similar between haplotypes, with 90.9% of Fabales **BUSCO** groups recovered as complete in the primary haplotype and 90.7% in the alternate haplotype (**Table 1A**). Recovery of the same marker groups was lower in the predicted transcripts of the primary haplotype (71.6%) compared to genome assembly (90.9%), suggesting that some conserved genes are present in the genome assembly but missing or incomplete in the annotation (**Table 1A-B**).

Results from gene function mapping suggest that some genes missing from the annotation are associated with important plant cell processes. For example, **Mercator4** indicates that only 84% of its defined important gene function categories are occupied by annotated proteins. Researchers investigating gene loss should therefore search for underlying sequences of a gene before analyzing any apparent absences from this annotation. Even with some missing sequences, functional genomic analyses are still possible by ranking overrepresentation of the gene ontologies successfully assigned to 23,261 *L. perennis* proteins. Landscape genomic analysis, for example, could make use of the presented gene annotation and protein ontologies to determine which molecular, cellular, and biological processes are enriched as populations of conservation concern experience stress from climate change or undergo assisted migration outside of the species native range.

The annotated haplotype has a larger assembly size than other *Lupinus* species but similar numbers of predicted protein-coding genes. The annotated haplotype spans 806 Mb compared to 620 Mb for Andean lupine (*L. mutabilis*) and 451 Mb for white lupine (*L. albus*). In contrast, *L*. *luteus* has a larger genome size at 963 Mb (Martinez-Hernandez *et al*., 2025). Repetitive sequences account for 70.5% of the primary haplotype assembly, compared with 64% in Andean lupine and 60% in white lupine. Corresponding protein-coding gene counts are 36,220, 37,754, and 38,258 in *L. perennis*, *L. mutabilis*, and *L. albus* (Hufnagel *et al*., 2020; Pancaldi *et al*., 2024). These comparisons suggest that repetitive DNA account for much of the differences between genome sizes.

Beyond comparisons of genome size and gene content, our reference expands the comparative genomic resources for the genus *Lupinus*. Currently, the genomes for *L. albus* (Hufnagel *et al*., 2020; Xu *et al*., 2020), *L. angustifolius* (Hane *et al*., 2017; Garg *et al*., 2022), *L. mutabilis* (Pancaldi *et al*., 2024), *L. luteus* (Martinez-Hernandez *et al*., 2025), and *L. cosentinii* (Susek *et al*., 2025; Yang *et al*., 2026) represent cultivated lupine, while *L. digitatus* (Susek *et al*., 2025; Yang *et al*., 2026) and *L. perennis* (this study) represent wild lupines. Comparisons among these five published genomes identified conserved gene-order blocks linking *L. perennis* scaffolds to corresponding regions in cultivated and wild lupines (**Fig. 3**). These gene relationships support future comparisons across this genus, which encompasses high diversity in life histories, growth forms, and habitats after rapid radiation events in western North America and the Andes (Drummond *et al*., 2012). Differences in gene retention following a shared whole-genome duplication further highlight variation in genome evolution within the genus (Yang *et al*., 2026). By adding a wild perennial reference, our assemblies support future investigation into the evolution and conservation of genomic regions associated with ecological and evolutionary diversity within the genus.

Our ongoing work uses the annotated reference genome to test predictions about *L. perennis*’s geographic range and conservation needs. As such, we have developed tools beyond the annotated genome itself. In particular, since our ongoing study relies on methods and inferences that are sensitive to duplication and paralogy, we tested a method to remove putative duplication and paralogy, and quantify the number of deviant sites. We found a large proportion of SNPs and genomic regions were prone to incorrect mapping due to paralogy, likely owing to the duplicated elements found in the *L. perennis* genome. To support future genomic study for this species, we provide a bioinformatic pipeline that adapts **ngsParalog** to remove population-specific paralogy. This pipeline is available on <u>GitHub</u> (https://github.com/socameron/lupinus-perennis-reference-genome/).

Our reference genome will help researchers explore diverse topics related to lupine biology. These include comparative genomics across the genus, conservation genomics of *L. perennis* in its native range, and the genomics underlying invasion in *L. perennis’* non-native range (Solstad *et al*., 2023). The reference genome is also applicable to agricultural research, as *L. albus*, *L. angustifolius*, and *L. mutabilis* are cultivated for their protein-rich seeds used in both animal and human foods (Hufnagel *et al*., 2020; Garg *et al*., 2022; Pancaldi *et al*., 2024). Altogether, we hope this reference will facilitate genomic research across diverse fields in agriculture, ecology, evolution, and conservation.

## Acknowledgements

We thank Jordan Zhang and Thomas Swale from Dovetail Genomics for supporting the construction of the reference genome. We also thank Génome Québec for performing the extractions and sequencing to generate whole-genome sequence data. We acknowledge that AI was used to help generate and edit code for some genome assessments and to produce some figures. This research was enabled in part by support provided by Calcul Québec and the Digital Research Alliance of Canada.

## Data Availability Statement

The reference assemblies are available under NCBI BioProject IDs PRJNA1540227 (haplotype 1) and PRJNA1540233 (haplotype 2). The initial annotation and genome assessments scripts are available on GitHub through https://github.com/socameron/lupinus-perennis-reference-genome/.

## Supplementary Material

Additional supporting information may be found in the *Supplementary Material* document.

