## Supplementary Materials for "A chromosome-level reference genome and annotation for sundial lupine (*Lupinus perennis*)"

### **Supplementary Methods**

##### 1. **RNA and annotation quality controls**

With the primary haplotype (haplotype 2), we identified and masked repetitive sequences to avoid incorrectly identifying repetitive elements as protein-coding genes. Specifically, we identified *de novo* repetitive sequences using **RepeatModeler** v2.0.1 (Flynn et al. 2020), **RECON** v1.08 (Bao and Eddy 2002) and **RepeatScout** v1.0.6 (Price et al. 2005). The resulting species-specific repeat library was used with **RepeatMasker** v4.1.0 to identify, classify, and mask repeats in the primary assembly.

We applied species-specific *ab initio* gene prediction models supported by the RNA and protein sequences. We first trained gene models using coding sequences from related legumes including chickpea (*Cicer arietinum*), white lupin (*Lupinus albus*), and narrow-leafed lupin (*Lupinus angustifolius*). We optimized the gene prediction model **AUGUSTUS** v2.5.5 through six training rounds and another gene model **SNAP** (2006-07-28) independently (Stanke and Waack 2003; Korf 2004). We then aligned RNA-seq reads from flower, leaf, root, stem, fruit, and seed to the masked primary assembly using **STAR** v2.7 (Dobin et al. 2013). We used **AUGUSTUS bam2hints** to generate evidence of intron position. We subsequently used **MAKER** which integrates **SNAP** and **AUGUSTUS** predictions, the RNA-seq intron hints, Swiss-Prot peptides (a protein database from **UniProt**), and proteins identified from the 3 training species with the soft-masked haplotype 2 assembly to identify evidence-supported gene models (Cantarel et al. 2007; Holt and Yandell 2011; The UniProt Consortium 2023). Only gene models predicted by both **SNAP** and **AUGUSTUS** were retained. Agreement between gene models, transcripts, and protein evidence were quantified using **MAKER**’s annotation edit distance, which we used to quantify evidence support. Lower AED values indicated stronger support for identified genes.

To assign putative functions to these genes, we searched for sequence similarity using **BLAST** against the protein database **UniProt** (Altschul et al. 1990; The UniProt Consortium 2023). We separately identified transfer RNA genes using **tRNAscan-SE** v2.0.5 (Chan et al. 2021). Finally, completeness of predicted transcripts were evaluated with **BUSCO** v4.1.2 against embryophyta_odb10 (1,614 orthologues) and with eukaryota_odb10 (255 orthologues) (Manni et al. 2021). All of this work was completed by Dovetail Genomics (Scotts Valley, California, USA).

##### 2. **Assembly assessment: Conserved-gene recovery**

We assessed the assembly quality quantifying how many conserved genes were recovered per haplotype assembly using two different **BUSCO** lineage datasets. The original Dovetail Genomics assessment used **BUSCO** v4.0.5 in genome mode with eukaryota_odb10 (255 orthologue groups; dataset release 10 September 2020). We additionally assessed the final FASTA assemblies using **BUSCO** v6.1.0 in genome mode (-m genome) with fabales_odb12 (7,843 orthologue groups; release 22 May 2026), using the default Miniprot pipeline (Miniprot v0.18-r281). Complete single-copy, complete duplicated, fragmented, and missing groups were reported separately for each haplotype and dataset.

##### 3. **Assembly assessment: Foreign-organism contamination**

We screened for foreign-organism contamination in both haplotype assemblies using NCBI **FCS**-**GX** v0.5.5 and the complete GX database (build 24 January 2023). We ran fcs.py screen genome with the assembly FASTA (--fasta), the database directory (--gx-db), and the *Lupinus perennis* taxonomic identifier (--tax-id 53236), using default screening criteria. No automated cleaning was applied, and the original assemblies were retained, given the absence of flagged sequences. We interpret the lack of flagged sequences as no contamination under this screen, as opposed to absolute proof that contamination was truly absent. Note that this assessment tool does not screen for adaptors or vectors.

##### 4. **Assembly assessment: Chloroplast and mitochondrial sequences**

We screened for chloroplast and mitochondrial sequence coverage by comparing each haplotype assembly with organellar genomes from the *Lupinus albus* reference. We completed searches using **BLAST+** v2.17.0 with the blastn task (-task blastn), a minimum sequence identity of 80%, and low-complexity filtering enabled (-dust yes). Alignments shorter than 200 bp were excluded. Overlapping alignment intervals were merged to calculate the proportion of each scaffold matching either chloroplast or mitochondrial reference without double-counting bases. We examined the extent of chloroplast and mitochondrial sequence similarity and its distribution across the 24 largest, presumed nuclear scaffolds and the remaining scaffolds to assess possible organellar origins or nuclear insertions of organellar DNA.

##### 5. **SNP detection using ANGSD**

We identified variant sites (i.e single nucleotide polymorphisms) per each sample population to produce input data for detecting paralogous sites. We used the software **ANGSD** (Korneliussen et al. 2014). Within **ANGSD**, we used the SAMtools genotype-likelihood model (-GL 1), applied a permissive SNP discover threshold (-SNP_pval 0.1), required minimum mapping and base qualities of 30 and 20 respectively (-minMapQ 30; -minQ 20), and retained properly paired reads (-only_proper_pairs 1). We also applied extended base-alignment quality adjustments (-baq 2) and reduced mapping qualities for reads with excessive mismatches using an adjustment coefficient of 50 (-C 50).

##### 6. **Putative paralogy detection using ngsParalog**

We identified candidate sites and genomic regions likely associated with paralogy for each population using **ngsParalog** (Linderoth 2018). We followed the main **ngsParalog** workflow by first generating population-specific pileups using **SAMtools** from aligned reads at polymorphic sites identified by **ANGSD** (Danecek et al. 2021). In this step, we excluded reads flagged as unmapped, failing quality checks, and duplicates (--ff UNMAP, QCFAIL, DUP). We used the ‘calcLR’ function first and applied a minimum base quality threshold of 20 (-minQ 20) and required at least one qualifying read for an individual to be considered covered (-mincov 1). We evaluated sites when approximately 40% of individuals within a population were covered using a minimum of ‘max[1, [0.4N]]’, where N is the number of individual BAM files (or individuals in this case). We then calculated *P* values using likelihood-ratio tests against a null hypothesis that reads covering a site originated from a single genomic locus. The null distribution comprised an equal mixture of a point mass at zero and a chi-square distribution with one degree of freedom. We adjusted *P* values using the Benjamini-Hochberg procedure across tested sites within each population and flagged sites with an adjusted *P* < 0.05 as candidates for paralogous read mapping (Benjamini and Hochberg 1995).

We then identified potential genomic regions of paralogy using the function ‘dupHMM’, which combines calcLR statistics and sequencing depth in a hidden Markov model. We supplied all candidate paralogous sites from calcLR without applying a Benjamini-Hochberg correction. We calculated site-level depth as the mean across all individuals within a population, including zero-depth individuals. Likelihood and depth records were matched by scaffold and position and placed in identical order. We estimated emission distribution parameters separately for each population using candidate sites pooled across all scaffolds (--paramOnly 1), excluding likelihood-ratio statistics above the 97.5^th^ percentile while fitting the alternative likelihood-ratio distribution (-lrquantile 0.975). We then supplied parameter estimates to dupHMM to infer paralogous regions along each scaffold, parallelizing jobs by scaffold (--paramfile).

We combined together significant calcLR sites and dupHMM regions to construct population-specific exclusion masks. Intervals were converted from 1-based inclusive coordinates to zero-based, half-open BED coordinates, retaining their full lengths, and overlapping intervals were merged. The combined masks were subtracted from all genomic sites, including invariant sites that might be required for downstream analyses. These lists of remaining sites were then supplied to **ANGSD** as inclusion for downstream genomic analyses. We interpret flagged sites and regions as evidence of potential paralogy or ambiguous read mapping, rather than sites or regions of confirmed gene duplications.

### **Supplementary Tables**

**Table S1:** Sample collection sites with their respective locations, population codes, year of sample collection, and average sequenced depth across the number of samples sequenced. The population code at that site is ordered by state/province, and site number within the state or province relative to other sites visited. Only sites relevant to this study are included in the table.

| **Site name, organization** | **State/Province, Country** | **Popln. code** | **Collection year** | **Avg depth, total samples** |
| --- | --- | --- | --- | --- |
| Miller Woods, Indiana Dunes National Park | Indiana, USA | IN.2 | 2022 | 8.3x, 27 |
| Maas Family Nature Preserve, Land Conservancy of West Michigan | Michigan, USA | MI.2 | 2022 | 8.4x, 27 |
| 4 Mile State Forest Grayling, Michigan Dept. of Natural Resources | Michigan, USA | MI.7 | 2024 | 10.7x, 20 |
| Lou Campbell Tall Grass Prairie, Metroparks Toledo | Ohio, USA | OH.1 | 2022 | 9.1x, 27 |
| St. Williams Conservation Preserve, Ontario Parks | Ontario, Canada | ON.3 | 2022 | 8.1x, 27 |
| High Park, City of Toronto | Ontario, Canada | ON.5 | 2022 | 7.4x, 27 |
| Lilac Valley, Private property | Ontario, Canada | ON.8 | 2022 | 8.5x, 27 |
| Pinery Provincial Park, Ontario Parks | Ontario, Canada | ON.9 | 2022 | 9.1x, 27 |
| Concord Pine Barrens, New Hampshire Dept. of Fish & Game | New Hampshire, USA | NH.1 | 2023 | 11.7x, 26 |
| Apollo North, Albany Pine Bush Preserve | New York, USA | NY.1 | 2023 | 12.3x, 27 |
| Stonebarn Savannah, Nachusa Grasslands | Illinois, USA | IL.1 | 2023 | 12.1x, 28 |
| Paul Bunyan Bike Trail, Minnesota Dept. of Natural Resources | Minnesota, USA | MN.2 | 2024 | 11.5x, 26 |
| Big Sandy Lake, Private property | Minnesota, USA | MN.3 | 2023 | 11.7x, 10 |
| Rushford Sand Barrens, Minnesota Dept. of Natural Resources | Minnesota, USA | MN.4 | 2024 | 11.6x, 27 |
| Greene Prairie, University of Wisconsin Madison Arboretum | Wisconsin, USA | WI.1 | 2023 | 12.3x, 27 |
| Fort McCoy Military Base, U.S Army | Wisconsin, USA | WI.2 | 2023 | 12.3x, 24 |
| Bauer Brockway Barrens SNA, Wisconsin Dept. of Natural Resources | Wisconsin, USA | WI.4 | 2023 | 12.5x, 27 |
| Namekagon Barrens Wildlife Area, Wisconsin Dept. of Natural Resources | Wisconsin, USA | WI.9 | 2023 | 12.2x, 20 |

**Table S2:** Assembly contiguity before and after Dovetail HiRise scaffolding. The haplotype input for the N50 metric is the N50.

| **Metric** | **Haplotype 1**  **Input** | **Haplotype 1**  **HiRise Scaffolding** | **Haplotype 2**  **Input** | **Haplotype 2**  **HiRise Scaffolding** |
| --- | --- | --- | --- | --- |
| Assembly span (bp) | 785,675,808 | 785,717,555 | 805,510,704 | 805,552,346 |
| Contig N50 (bp) | 2,898,678 | 2,896,735 | 3,246,732 | 3,191,557 |
| Scaffold N50 (bp) | - | 27,969,419 | - | 29,266,999 |
| Contig (Input) and Scaffold L50 | 78 | 13 | 76 | 13 |
| N90 (bp) | 298,599 | 1,454,890 | 544,782 | 3,574,288 |
| L90 | 350 | 35 | 285 | 34 |
| Largest scaffold (bp) | 12,077,409 | 37,948,894 | 11,089,115 | 38,117,124 |
| Number of scaffolds | 2,037 | 1,657 | 1,055 | 684 |
| Scaffolds > 1 kbp | 2,037 | 1,657 | 1,055 | 684 |
| Number of gaps | 0 | 405 | 0 | 402 |
| Ns per 100 kbp | 0.00 | 5.32 | 0.00 | 5.18 |

**Table S3:** **(A)** Population-specific, **(B)** assembly-wide, and **(C)** unique counts of putative paralogous sites identified by ‘calcLR’ in the ngsParalog software (Linderoth 2018). In **(B)**, the unique counts are unions of coordinates across the 18 populations. A Benjamini-Hochberg correction at *q* < 0.05 was applied to filter for potential false discovery. The ‘Other 660’ columns refer to the putative non-chromosomal components of the assembly.

| **A. Population-specific calcLR counts of putative paralogous sites.** | | | | | | | | | |
| --- | --- | --- | --- | --- | --- | --- | --- | --- | --- |
| **Population** | **All 684 Tested** | **All 684 Deviant** | **All 684**  **%** | **Main 24 Tested** | **Main 24 Deviant** | **Main 24 %** | **Other 660 Tested** | **Other 660 Deviant** | **Other 660 %** |
| E.NY.1 / APB | 14,704,790 | 7,125,944 | 48.46 | 13,425,391 | 6,453,132 | 48.07 | 1,279,399 | 672,812 | 52.59 |
| E.MN.3 / BSL | 4,833,540 | 2,932,801 | 60.68 | 4,470,802 | 2,698,566 | 60.36 | 362,738 | 234,235 | 64.57 |
| E.WI.4 / BSNA | 11,327,814 | 6,052,566 | 53.43 | 10,367,553 | 5,478,739 | 52.85 | 960,261 | 573,827 | 59.76 |
| E.NH.1 / CPB | 13,483,512 | 6,712,335 | 49.78 | 12,430,241 | 6,150,497 | 49.48 | 1,053,271 | 561,838 | 53.34 |
| C.WI.2 / FMB | 10,538,773 | 5,859,927 | 55.60 | 9,686,750 | 5,344,682 | 55.18 | 852,023 | 515,245 | 60.47 |
| E.MI.7 / GRAY | 6,404,676 | 4,522,953 | 70.62 | 5,805,202 | 4,098,377 | 70.60 | 599,474 | 424,576 | 70.82 |
| E.ON.5 / HPW | 7,691,055 | 2,352,910 | 30.59 | 7,137,758 | 2,118,281 | 29.68 | 553,297 | 234,629 | 42.41 |
| C.IN.2 / IDNP-MW | 8,590,745 | 3,286,365 | 38.25 | 7,944,520 | 2,953,606 | 37.18 | 646,225 | 332,759 | 51.49 |
| C.OH.1 / LCTGP | 9,192,781 | 3,505,135 | 38.13 | 8,512,112 | 3,164,185 | 37.17 | 680,669 | 340,950 | 50.09 |
| C.MI.2 / MFNP | 8,236,286 | 3,031,569 | 36.81 | 7,679,438 | 2,753,244 | 35.85 | 556,848 | 278,325 | 49.98 |
| E.WI.9 / NBWA | 7,479,759 | 4,142,662 | 55.38 | 6,829,258 | 3,723,042 | 54.52 | 650,501 | 419,620 | 64.51 |
| C.IL.1 / NGP | 10,189,953 | 5,664,614 | 55.59 | 9,334,913 | 5,135,359 | 55.01 | 855,040 | 529,255 | 61.90 |
| E.MN.2 / PBBT | 8,555,932 | 4,724,893 | 55.22 | 7,879,356 | 4,280,701 | 54.33 | 676,576 | 444,192 | 65.65 |
| E.ON.9 / PPP | 7,929,297 | 3,068,371 | 38.70 | 7,341,504 | 2,765,947 | 37.68 | 587,793 | 302,424 | 51.45 |
| E.ON.8 / RLPLV | 7,013,348 | 2,047,802 | 29.20 | 6,454,100 | 1,829,491 | 28.35 | 559,248 | 218,311 | 39.04 |
| C.MN.4 / RSB | 8,725,391 | 4,851,840 | 55.61 | 7,965,970 | 4,366,939 | 54.82 | 759,421 | 484,901 | 63.85 |
| C.ON.3 / SWCP | 9,293,724 | 3,300,661 | 35.51 | 8,654,866 | 2,995,560 | 34.61 | 638,858 | 305,101 | 47.76 |
| C.WI.1 / UWA | 9,767,449 | 5,610,811 | 57.44 | 8,873,454 | 5,060,184 | 57.03 | 893,995 | 550,627 | 61.59 |

| **B. Assembly-wide counts of putative paralogous sites.** | | | | | | |
| --- | --- | --- | --- | --- | --- | --- |
| **Scaffold group** | **Unique tested** | **Unique deviant** | **Deviant (%)** | **Population-site tests** | **Population-site flags** | **Flagged (%)** |
| All 684 scaffolds | 72,311,918 | 40,153,705 | 55.53 | 163,958,825 | 78,794,159 | 48.06 |
| Main 24 scaffolds | 64,781,593 | 36,027,392 | 55.61 | 150,793,188 | 71,370,532 | 47.33 |
| Other 660 scaffolds | 7,530,325 | 4,126,313 | 54.80 | 13,165,637 | 7,423,627 | 56.39 |

**C. Sharing of putative paralogous sites across all 684 scaffolds.**

| **Populations flagging site** | **Unique deviant sites** | **Share (%)** | **Populations flagging site** | **Unique deviant sites** | **Share (%)** |
| --- | --- | --- | --- | --- | --- |
| 1 | 30,682,712 | 76.41 | 10 | 247,042 | 0.62 |
| 2 | 3,712,501 | 9.25 | 11 | 221,435 | 0.55 |
| 3 | 1,380,594 | 3.44 | 12 | 195,807 | 0.49 |
| 4 | 838,971 | 2.09 | 13 | 175,354 | 0.44 |
| 5 | 603,444 | 1.50 | 14 | 159,308 | 0.40 |
| 6 | 470,132 | 1.17 | 15 | 143,018 | 0.36 |
| 7 | 385,838 | 0.96 | 16 | 122,711 | 0.31 |
| 8 | 325,011 | 0.81 | 17 | 108,814 | 0.27 |
| 9 | 281,412 | 0.70 | 18 | 99,601 | 0.25 |

**Table S4:** Putative paralogous sites discovered across **(A)** the entire haplotype 2, **(B)** the largest 24 scaffolds only, and **(C)** the smaller 660 scaffolds, with **(D)** remaining callable sites after removing paralogous sites. Putative paralogous sites were identified by the functions ‘calcLR’ and ‘dupHMM’ from the software **ngsParalog** (Linderoth 2018). In the table, *N* is the number of analyzed individuals. Overlapping or adjacent HMM intervals were merged. Union = HMM intervals plus significant calcLR sites. Percentages were calculated relative to the total assembly length, including gaps and ambiguous bases. Scaffolds with fewer than two tested sites were deemed unassessable. The overlap column counts significant calcLR sites falling within HMM intervals (calcLR sites in dupHMM). Union spans include calcLR and dupHMM with overlapping bases counted once.

| **A. Population-specific dupHMM regions across all 684 scaffolds.** | | | | | | | | |
| --- | --- | --- | --- | --- | --- | --- | --- | --- |
| **Population** | ***N*** | **Unassessable scaffolds** | **Merged dupHMM regions** | **dupHMM span (Mb)** | **dupHMM (%)** | **calcLR sites in dupHMM** | **Union span (Mb)** | **Union (%)** |
| E.NY.1 / APB | 27 | 251 | 1,367,630 | 56.360 | 7.00 | 3,294,902 | 60.191 | 7.47 |
| E.MN.3 / BSL | 10 | 365 | 673,015 | 247.974 | 30.78 | 2,528,806 | 248.378 | 30.83 |
| E.WI.4 / BSNA | 27 | 246 | 1,041,717 | 54.617 | 6.78 | 2,525,417 | 58.144 | 7.22 |
| E.NH.1 / CPB | 26 | 257 | 1,258,019 | 59.473 | 7.38 | 3,128,132 | 63.057 | 7.83 |
| C.WI.2 / FMB | 24 | 260 | 966,716 | 54.370 | 6.75 | 2,355,409 | 57.874 | 7.18 |
| E.MI.7 / GRAY | 20 | 327 | 631,126 | 68.079 | 8.45 | 1,810,085 | 70.791 | 8.79 |
| E.ON.5 / HPW | 27 | 368 | 614,843 | 53.183 | 6.60 | 1,687,244 | 53.849 | 6.68 |
| C.IN.2 / IDNP-MW | 27 | 371 | 742,165 | 63.308 | 7.86 | 2,202,647 | 64.392 | 7.99 |
| C.OH.1 / LCTGP | 27 | 366 | 825,347 | 67.490 | 8.38 | 2,402,440 | 68.593 | 8.51 |
| C.MI.2 / MFNP | 27 | 363 | 714,513 | 59.275 | 7.36 | 2,044,032 | 60.262 | 7.48 |
| E.WI.9 / NBWA | 20 | 318 | 698,687 | 58.171 | 7.22 | 1,869,523 | 60.444 | 7.50 |
| C.IL.1 / NGP | 28 | 268 | 942,286 | 56.953 | 7.07 | 2,444,519 | 60.173 | 7.47 |
| E.MN.2 / PBBT | 26 | 278 | 790,677 | 58.535 | 7.27 | 2,122,541 | 61.138 | 7.59 |
| E.ON.9 / PPP | 27 | 374 | 698,252 | 65.855 | 8.18 | 2,085,619 | 66.837 | 8.30 |
| E.ON.8 / RLPLV | 27 | 354 | 571,083 | 45.784 | 5.68 | 1,456,693 | 46.376 | 5.76 |
| C.MN.4 / RSB | 27 | 288 | 814,280 | 56.875 | 7.06 | 2,120,385 | 59.606 | 7.40 |
| C.ON.3 / SWCP | 27 | 357 | 793,700 | 64.253 | 7.98 | 2,307,247 | 65.247 | 8.10 |
| C.WI.1 / UWA | 27 | 255 | 878,770 | 54.574 | 6.77 | 2,235,463 | 57.949 | 7.19 |

| **B.  Population-specific dupHMM regions across the largest 24 scaffolds.** | | | | | | | | |
| --- | --- | --- | --- | --- | --- | --- | --- | --- |
| **Population** | ***N*** | **Unassessable scaffolds** | **Merged dupHMM regions** | **dupHMM span (Mb)** | **dupHMM (%)** | **calcLR sites in dupHMM** | **Union span (Mb)** | **Union (%)** |
| E.NY.1 / APB | 27 | 0 | 1,255,222 | 49.657 | 7.27 | 3,030,697 | 53.079 | 7.77 |
| E.MN.3 / BSL | 10 | 0 | 616,348 | 211.790 | 31.01 | 2,309,233 | 212.179 | 31.07 |
| E.WI.4 / BSNA | 27 | 0 | 951,085 | 47.172 | 6.91 | 2,310,795 | 50.340 | 7.37 |
| E.NH.1 / CPB | 26 | 0 | 1,156,239 | 52.564 | 7.70 | 2,888,219 | 55.827 | 8.17 |
| C.WI.2 / FMB | 24 | 0 | 888,037 | 47.191 | 6.91 | 2,172,681 | 50.363 | 7.37 |
| E.MI.7 / GRAY | 20 | 0 | 570,907 | 57.562 | 8.43 | 1,639,101 | 60.021 | 8.79 |
| E.ON.5 / HPW | 27 | 0 | 557,934 | 44.579 | 6.53 | 1,521,240 | 45.176 | 6.61 |
| C.IN.2 / IDNP-MW | 27 | 0 | 671,872 | 54.129 | 7.93 | 1,986,789 | 55.095 | 8.07 |
| C.OH.1 / LCTGP | 27 | 0 | 749,463 | 57.860 | 8.47 | 2,189,820 | 58.835 | 8.61 |
| C.MI.2 / MFNP | 27 | 0 | 652,409 | 51.654 | 7.56 | 1,864,628 | 52.542 | 7.69 |
| E.WI.9 / NBWA | 20 | 0 | 630,719 | 50.151 | 7.34 | 1,698,763 | 52.175 | 7.64 |
| C.IL.1 / NGP | 28 | 0 | 861,551 | 49.729 | 7.28 | 2,241,174 | 52.623 | 7.70 |
| E.MN.2 / PBBT | 26 | 0 | 719,294 | 48.355 | 7.08 | 1,926,353 | 50.709 | 7.42 |
| E.ON.9 / PPP | 27 | 0 | 632,904 | 56.902 | 8.33 | 1,894,210 | 57.774 | 8.46 |
| E.ON.8 / RLPLV | 27 | 0 | 512,846 | 40.701 | 5.96 | 1,311,039 | 41.220 | 6.03 |
| C.MN.4 / RSB | 27 | 0 | 738,510 | 49.153 | 7.20 | 1,922,253 | 51.598 | 7.55 |
| C.ON.3 / SWCP | 27 | 0 | 723,129 | 54.489 | 7.98 | 2,102,455 | 55.382 | 8.11 |
| C.WI.1 / UWA | 27 | 0 | 801,780 | 48.303 | 7.07 | 2,053,888 | 51.309 | 7.51 |

| **C. Population-specific dupHMM regions across all 660 scaffolds excluding the largest 24.** | | | | | | | | |
| --- | --- | --- | --- | --- | --- | --- | --- | --- |
| **Population** | ***N*** | **Unassessable scaffolds** | **Merged dupHMM regions** | **dupHMM span (Mb)** | **dupHMM (%)** | **calcLR sites in dupHMM** | **Union span (Mb)** | **Union (%)** |
| E.NY.1 / APB | 27 | 251 | 112,408 | 6.703 | 5.47 | 264,205 | 7.112 | 5.80 |
| E.MN.3 / BSL | 10 | 365 | 56,667 | 36.185 | 29.53 | 219,573 | 36.199 | 29.54 |
| E.WI.4 / BSNA | 27 | 246 | 90,632 | 7.445 | 6.08 | 214,622 | 7.805 | 6.37 |
| E.NH.1 / CPB | 26 | 257 | 101,780 | 6.908 | 5.64 | 239,913 | 7.230 | 5.90 |
| C.WI.2 / FMB | 24 | 260 | 78,679 | 7.179 | 5.86 | 182,728 | 7.511 | 6.13 |
| E.MI.7 / GRAY | 20 | 327 | 60,219 | 10.516 | 8.58 | 170,984 | 10.770 | 8.79 |
| E.ON.5 / HPW | 27 | 368 | 56,909 | 8.605 | 7.02 | 166,004 | 8.673 | 7.08 |
| C.IN.2 / IDNP-MW | 27 | 371 | 70,293 | 9.180 | 7.49 | 215,858 | 9.297 | 7.59 |
| C.OH.1 / LCTGP | 27 | 366 | 75,884 | 9.629 | 7.86 | 212,620 | 9.758 | 7.96 |
| C.MI.2 / MFNP | 27 | 363 | 62,104 | 7.621 | 6.22 | 179,404 | 7.720 | 6.30 |
| E.WI.9 / NBWA | 20 | 318 | 67,968 | 8.019 | 6.54 | 170,760 | 8.268 | 6.75 |
| C.IL.1 / NGP | 28 | 268 | 80,735 | 7.225 | 5.90 | 203,345 | 7.550 | 6.16 |
| E.MN.2 / PBBT | 26 | 278 | 71,383 | 10.180 | 8.31 | 196,188 | 10.428 | 8.51 |
| E.ON.9 / PPP | 27 | 374 | 65,348 | 8.952 | 7.31 | 191,409 | 9.063 | 7.40 |
| E.ON.8 / RLPLV | 27 | 354 | 58,237 | 5.083 | 4.15 | 145,654 | 5.156 | 4.21 |
| C.MN.4 / RSB | 27 | 288 | 75,770 | 7.722 | 6.30 | 198,132 | 8.009 | 6.54 |
| C.ON.3 / SWCP | 27 | 357 | 70,571 | 9.764 | 7.97 | 204,792 | 9.864 | 8.05 |
| C.WI.1 / UWA | 27 | 255 | 76,990 | 6.271 | 5.12 | 181,575 | 6.640 | 5.42 |

| **D. Amounts and proportions of the callable sequences removed by calcLR and dupHMM masks for the 24 main scaffolds.** | | | | | | | |
| --- | --- | --- | --- | --- | --- | --- | --- |
| **Population** | **Callable (Mb)** | **dupHMM removed (Mb)** | **dupHMM removed (%)** | **calcLR removed (Mb)** | **Union removed (Mb)** | **Union removed (%)** | **Retained (Mb)** |
| E.NY.1 / APB | 681.616 | 49.570 | 7.27 | 6.453 | 52.993 | 7.77 | 628.623 |
| E.MN.3 / BSL | 672.259 | 207.917 | 30.93 | 2.699 | 208.306 | 30.99 | 463.953 |
| E.WI.4 / BSNA | 680.835 | 47.004 | 6.90 | 5.479 | 50.172 | 7.37 | 630.663 |
| E.NH.1 / CPB | 680.886 | 52.380 | 7.69 | 6.150 | 55.642 | 8.17 | 625.244 |
| C.WI.2 / FMB | 680.548 | 47.082 | 6.92 | 5.345 | 50.254 | 7.38 | 630.294 |
| E.MI.7 / GRAY | 671.732 | 56.509 | 8.41 | 4.098 | 58.969 | 8.78 | 612.763 |
| E.ON.5 / HPW | 681.466 | 44.525 | 6.53 | 2.118 | 45.122 | 6.62 | 636.344 |
| C.IN.2 / IDNP-MW | 680.907 | 53.999 | 7.93 | 2.954 | 54.966 | 8.07 | 625.941 |
| C.OH.1 / LCTGP | 681.417 | 57.770 | 8.48 | 3.164 | 58.744 | 8.62 | 622.673 |
| C.MI.2 / MFNP | 680.774 | 51.541 | 7.57 | 2.753 | 52.430 | 7.70 | 628.344 |
| E.WI.9 / NBWA | 678.454 | 49.819 | 7.34 | 3.723 | 51.843 | 7.64 | 626.611 |
| C.IL.1 / NGP | 680.551 | 49.605 | 7.29 | 5.135 | 52.499 | 7.71 | 628.052 |
| E.MN.2 / PBBT | 679.538 | 48.134 | 7.08 | 4.281 | 50.488 | 7.43 | 629.050 |
| E.ON.9 / PPP | 681.031 | 56.754 | 8.33 | 2.766 | 57.625 | 8.46 | 623.406 |
| E.ON.8 / RLPLV | 682.478 | 40.694 | 5.96 | 1.829 | 41.213 | 6.04 | 641.266 |
| C.MN.4 / RSB | 679.067 | 48.911 | 7.20 | 4.367 | 51.356 | 7.56 | 627.712 |
| C.ON.3 / SWCP | 681.402 | 54.441 | 7.99 | 2.996 | 55.334 | 8.12 | 626.068 |
| C.WI.1 / UWA | 679.041 | 48.101 | 7.08 | 5.060 | 51.107 | 7.53 | 627.934 |

### **Supplementary Figures**

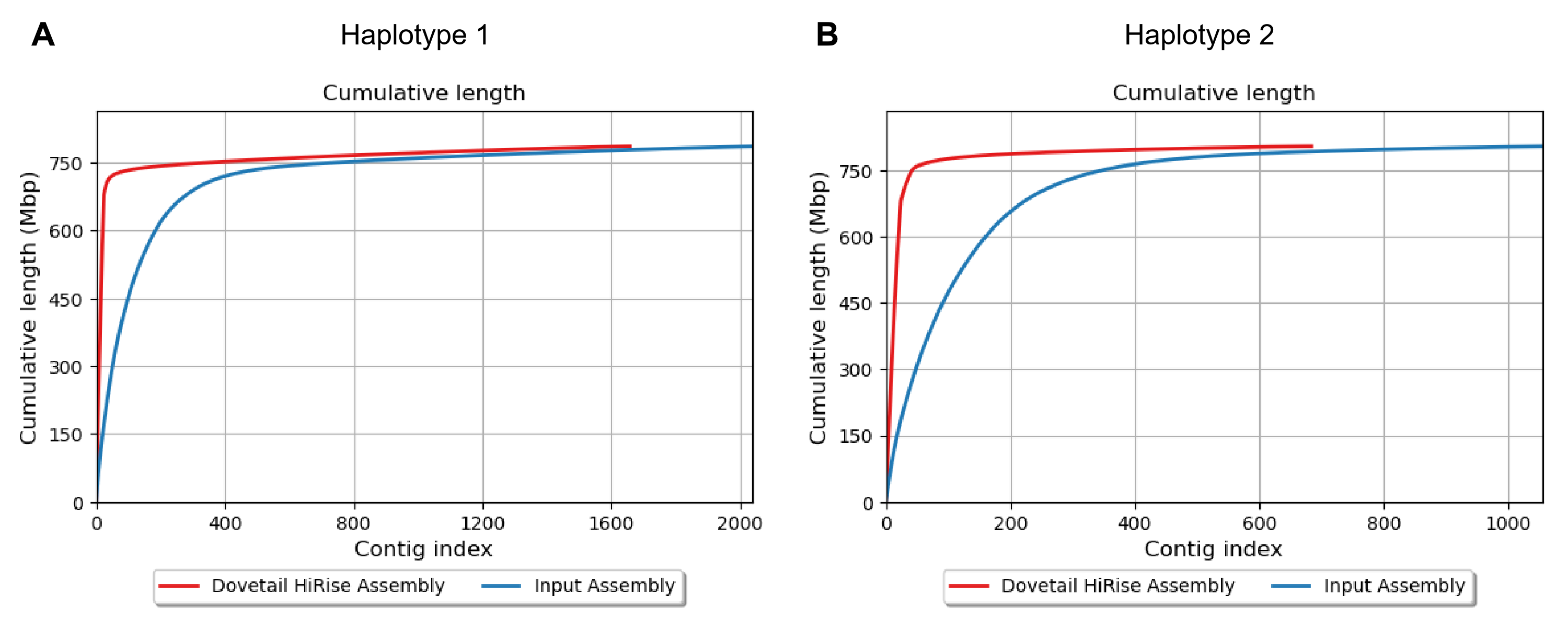

**Figure S1****:** Comparisons of scaffolding assembly results between input and Dovetail HiRise assemblies for (**A**) haplotype 1 (alternate) and (**B**) haplotype 2 (primary).

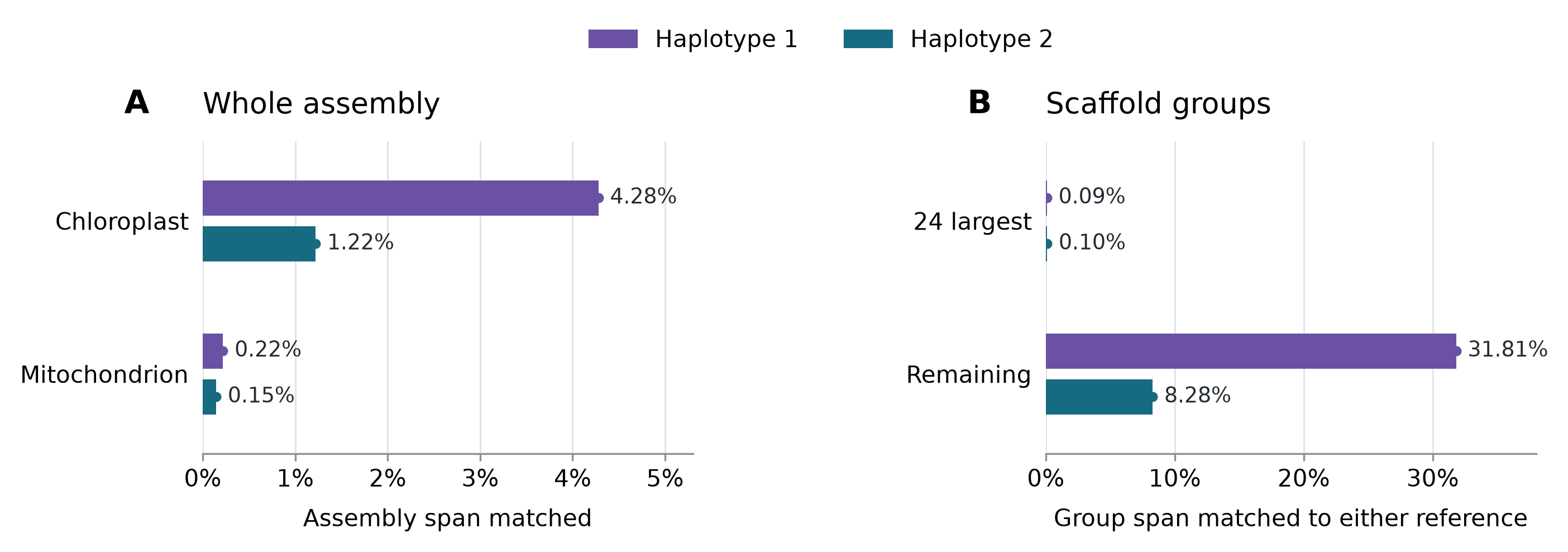

**Figure S2:** Sequence similarity to the *Lupinus albus* chloroplast and mitochondrial references in the two *Lupinus perennis* haplotype assemblies. **(A)** Percentage of the entire assembly. **(B)** Percentage of the 24 largest scaffolds or of all remaining scaffolds. For a sequence to be considered similar, we required **BLAST**+ alignments to share at least 80% identity, an alignment length of at least 200 bp, and an E-value ≤ 10^-20^. Overlapping intervals on the assembly were merged within each reference in **A** and across both references (chloroplast and mitochondria) in **B**. A base matching both references contributes to both categories (chloroplast and mitochondria) in **A** and is counted once in **B**.
